# A divergent TATA box-binding protein is essential for protein coding gene transcription in *Toxoplasma gondii*

**DOI:** 10.64898/2026.12.17.774738

**Authors:** Olivia H. Beauchamp, Somer Loto, Joseph L. Sevigny, Bruno Martorelli Di Genova, W. Kelley Thomas, Victoria Jeffers

## Abstract

*Toxoplasma gondii* is a globally prevalent apicomplexan parasite capable of establishing lifelong infection in a broad range of hosts. Persistence and maintenance of infection of the parasite is highly dependent on dynamic regulation of gene expression between developmental stages. While significant advances have been made in understanding how epigenetic and DNA-binding transcriptional regulators modulate gene expression in *Toxoplasma*, the mechanisms governing transcriptional initiation remain poorly defined. Unlike canonical eukaryotic systems, *Toxoplasma* lacks classical promoter elements such as the TATA box, with transcriptional start sites embedded within the +1 nucleosome, raising fundamental questions about how basal transcription machinery recognizes promoters and recruits RNA Polymerases. Here, we report that *Toxoplasma* encodes three essential TATA-Binding Protein (TBP) homologs, TgTBP1-TgTBP3, each exhibiting divergent structural features, including a TBP-like protein (TgTBP3) predicted to lack DNA binding capability. Inducible knockdown of one of these homologs, TgTBP1, results in rapid cessation of parasite replication, severe defects in endodyogeny, and rapid widespread transcriptional dysregulation, demonstrated by significant downregulation of nuclear-encoded protein coding genes. Together, these findings establish TgTBP1 as the sole TBP regulator of protein-coding gene expression in *Toxoplasma* and highlight a critical gap in our understanding of transcriptional initiation in apicomplexan parasites.

## INTRODUCTION

Transcriptional regulation is coordinated by chromatin accessibility, histone modifications, and transcription factor availability (1–3). In eukaryotes, transcription by each RNA polymerase (Pol I-III) is governed by distinct initiation mechanisms with TATA box-binding protein (TBP) essential for recruitment of all three RNA polymerases (4–7). For protein coding genes, polymerase II (pol II) coordinates with conserved general transcription factors (GTFs) that assemble into the pre-initiation complex (PIC) which serves as a major regulatory checkpoint, as promoter recognition ensures accurate positioning at the transcriptional start site (8–12).

In the canonical eukaryotic model of transcriptional initiation, the first step in formation of the PIC is binding of TBP to the promoter in the vicinity of the transcriptional start site (TSS). TBP is highly conserved saddle-shaped protein in eukaryotes consisting of two major and minor grooves (13). It was first identified for its role in the RNA pol II PIC composed of the ∼1.3MDa TFIID complex containing 13-14 TBP associated factors (TAFs) and association with TFII-factors and was later found to also participate in RNA pol I and III recruitment (4, 14–16). TBP is evolutionarily expanded across eukaryotes with additional identification of TBP-Related Factors, including TRF1 (insects), TRF2 (metazoans) and TRF3 (vertebrates) (17–19). Across eukaryotes, TBP variants have been implicated in tissue-specific and developmental regulatory roles, likely governed by tissue-specific expression patterns, differential protein–protein interactions with other general transcription factors (GTFs) such as TFIIA and TFIIB, and differences in binding dynamics at TATA-containing versus TATA-less promoters (7, 20, 21). It was therefore anticipated that the expansion of TBP paralogues in multicellular organisms served to support tissue-specific transcriptional programs and gametogenesis. Consistent with this view, the identification of a single TBP homologue in yeast reinforced the notion that unicellular organisms rely on one TBP to fulfill the conserved role in transcriptional initiation.

The discovery of multiple TBP paralogues in more divergent unicellular eukaryotes challenges this paradigm, suggesting that the functional diversification of TBPs is not exclusively linked to cellular differentiation or multicellularity, but may serve broader regulatory roles in single-celled organisms as well. Studies in *Entamoeba histolytica, Cryptosporidium parvum*, *Plasmodium falciparum* and *Trichomonas vaginalis,* species that all encode at least two TBP-like homologues, have demonstrated that each TBP homologue is sufficient to bind promoter sequences *in vitro* (22–25). Nevertheless, the functional characterization of each of these distinct TBP paralogues, particularly with respect to the molecular mechanism of promoter recognition and DNA binding, and their roles in PIC assembly, remains limited. In the apicomplexan parasite *Toxoplasma gondii*, our understanding of transcriptional regulation has largely centered on regulators of chromatin structure and histone modifications, as well as their interactions with the ApiAP2 family of DNA-binding proteins. Yet, the fundamental mechanisms governing transcriptional initiation, including promoter architecture, promoter recognition, and RNA polymerase recruitment remain poorly understood. Notably, prior analyses have identified few conserved sequence motifs upstream of *Toxoplasma* coding regions that are characteristic of canonical eukaryotic promoters, suggesting that the mechanisms of promoter recognition in this globally prevalent parasite may be fundamentally divergent from those of humans and other model organisms (26, 27).

In this study, we identified three putative TBP homologues in *Toxoplasma* and investigated the role of TgTBP1 in tachyzoites, the asexual stage responsible for acute disease. Through sequence and structural analysis, we confirmed TgTBP1 shares the domain architecture of TBP proteins and report the presence of additional TBP homologs in *Apicomplexa*. Inducible knockdown of TgTBP1 demonstrates that it is essential for progression through the lytic cycle. We performed immunofluorescent microscopy and found that depletion of TgTBP1 results in rapid morphological defects for the parasite. Further supporting its role in transcription, knockdown resulted in catastrophic disruption of parasite protein coding gene expression. We conclude that TgTBP1 is vitally essential for transcriptional initiation of all nuclear encoded protein coding genes.

## RESULTS

### Identification of TBP homologs in Apicomplexa

The *Toxoplasma* genome encodes two annotated proteins that share similarity with human TBP: TgTBP1 (*TGME49_291080)* and TgTBP2 (*TGME49_258680)*. Using PSI-BLAST to compare TBP sequences from metazoans and plants to the *Toxoplasma* genome, we identified a third, previously unreported TBP-like protein *TGME49_236280* that we have named TgTBP3. This expansion of TBPs in *Toxoplasma* prompted us to examine additional homologs that are present in other apicomplexan species using annotated amino acid sequences available on VEuPathDB.org. Across *Aconoidasida* we recovered three TBP homologues; although the third is absent from the annotated proteome in *P. falciparum, P. berghei* and *P. knowlesi,* and was identified only at the genome level. Within gregarines and the *Cryptosporidium* genus we identified only two TBP homologues per species, consistent with an ancestral apicomplexan TBP3 that was subsequently lost in *Cryptosporidium* and in gregarines. (Supplemental Table 1). Phylogenetic analysis of full-length apicomplexan TBP amino acid sequences revealed the TBP cluster from *Aconoidasiada* and *Cryptosporidium* species diverged earlier relative to TBPs in the coccidian clade (Fig. 1A&B). Notably, among the apicomplexan TBPs, TgTBP2 and its orthologs are most closely aligned with the canonical TBP found in animals and plants, suggesting that this paralog represents the ancestral TBP function within the phylum. Structural alignment of *Toxoplasma* TBPs, predicted using AlphaFold3, with the crystal structure of human TBP demonstrates strong conservation of the canonical saddle-shaped fold, supporting a conserved role for these proteins in transcription initiation (Fig. 1C, Supplemental Fig. 1A).

**Figure 1.**
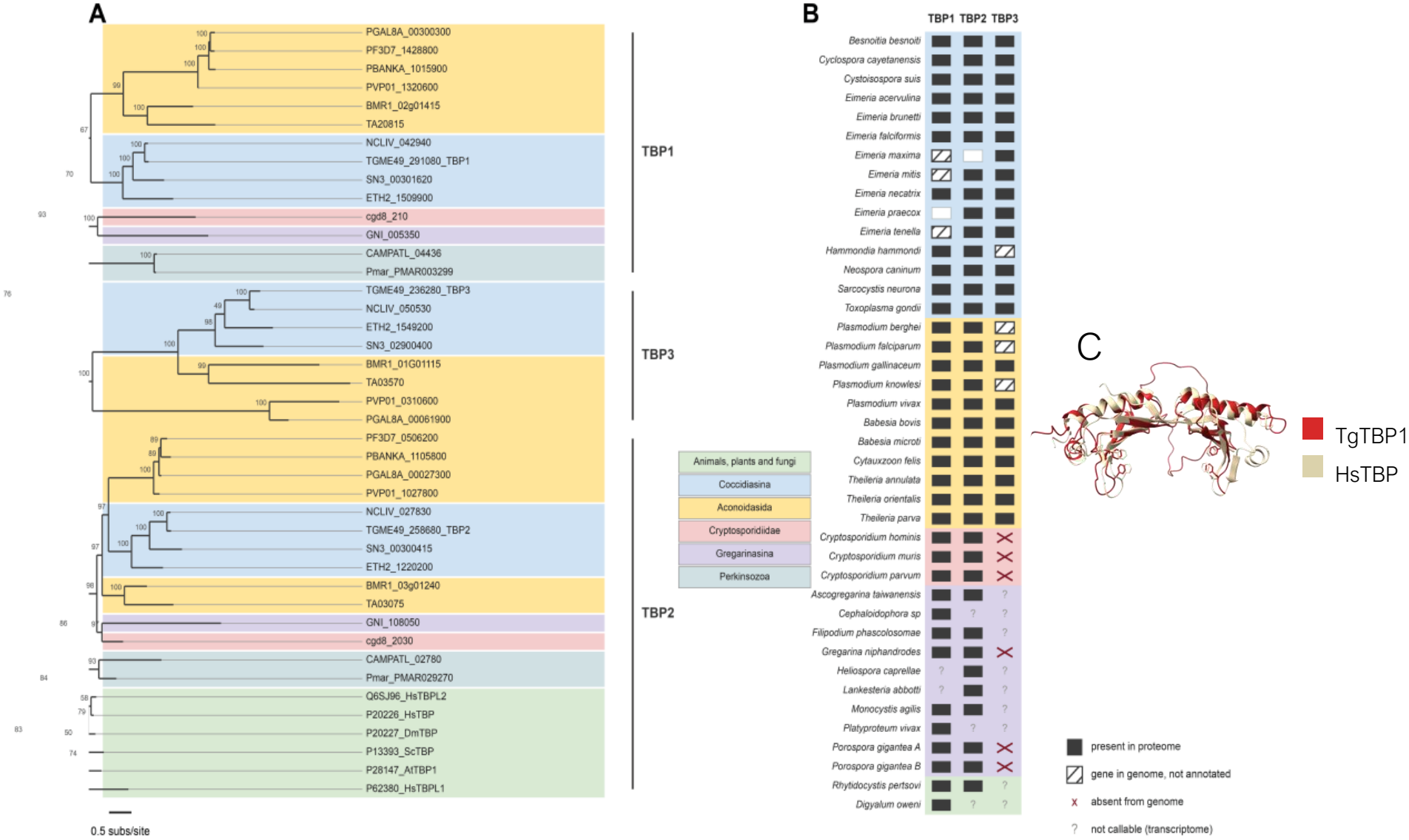
TBP homologues across *Apicomplexa*. A. Phylogenetic tree comparing apicomplexan TBPs to TBP homologues from selected alveolate, animal and plant genomes. Apicomplexan TBPs form three distinct clusters representing the evolutionary trajectories of TBP1, TBP2 and TBP3. The apicomplexan TBP2 cluster groups most closely with the canonical TBP from animals and plants, suggesting that TBP2 may represent the ancestrally derived TBP homologue in apicomplexans. B. Conservation of multiple TBP homologues across apicomplexan organisms. C. Structural prediction of TgTBP1 (red) *with H. sapiens* TBP PDB:1TGH (cream) identifying phenylalanine residues involved in DNA intercalation.

Among the *Toxoplasma* and coccidian TBP homologs, we observed that the homologs contain intrinsically disordered loop(s) within the DNA-binding domain that are not observed in other lineages. Sequence alignment of the three *Toxoplasma* TgTBPs revealed that each homologue retains only a subset of the amino acids essential for direct DNA-protein interactions. In canonical TBP-DNA binding, positively charged lysine and arginine residues stabilize contact with the negatively charged phosphate backbone, while phenylalanine residues insert into the minor groove to induce DNA bending (7, 28). Among the *Toxoplasma* homologues, TgTBP1 lacks all three arginines, only one of two lysines, but retains all four phenylalanine residues. TgTBP2 retains two of three arginines, one of the two lysines, and three of the four phenylalanine residues (Fig. 1B and Supp. Fig.1). In contrast, TgTBP3 possesses only a single lysine residue, suggesting that unlike TgTBP1 and TgTBP2, which are both predicted to retain some DNA-binding capacity, TgTBP3 may have limited or no DNA binding activity through the canonical mechanisms observed in TBPs in other organisms (28) (Fig. 1B). Based on the sequence and structural conservation with apicomplexan and metazoan TBPs, we prioritized functional characterization on TgTBP1.

### Rapid, inducible knockdown of TgTBP1

A genome wide CRISPR screen to evaluate the essentiality of genes in *Toxoplasma* tachyzoites reported a low fitness score for *tgtbp1* (-4.81), indicating that the gene is likely essential (29). To experimentally test the essentiality of *tgtbp1* we generated an inducible TgTBP1-knockdown line using the IAA regulated mini auxin inducible degradation (mAID) system. The transgenic line was generated by integrating the mAID tag in-frame at the 3’ end of the *tgtbp1* gene to encode a C-terminally tagged protein that includes a 5xTy epitope tag for protein detection and quantification. The inserted sequence also includes a dihydrofolate reductase (*dhfr*) for drug selection with pyrimethamine, fused to the *Oryza sativa* Transport inhibitor response 1 protein (Tir1) with a self-cleaving *Thosea asigna* virus 2A (T2A) peptide (Fig 2A) (30). Following cloning by limiting dilution, integration of the mAID cassette at the *tgtbp1* locus and disruption of the endogenous 3’UTR was confirmed by genomic PCR (Fig. 2B). Western blotting of protein lysates from TgTBP1^mAID-Ty^ parasites show that protein levels are completely ablated 30 mins after the addition of indole-3-acetic acid (IAA) to the medium (Fig 2C). Consistent with this, immunofluorescence microscopy demonstrated complete loss of nuclear TgTBP1^mAID-Ty^ signal following knockdown (Fig. 2D).

**Figure 2.**
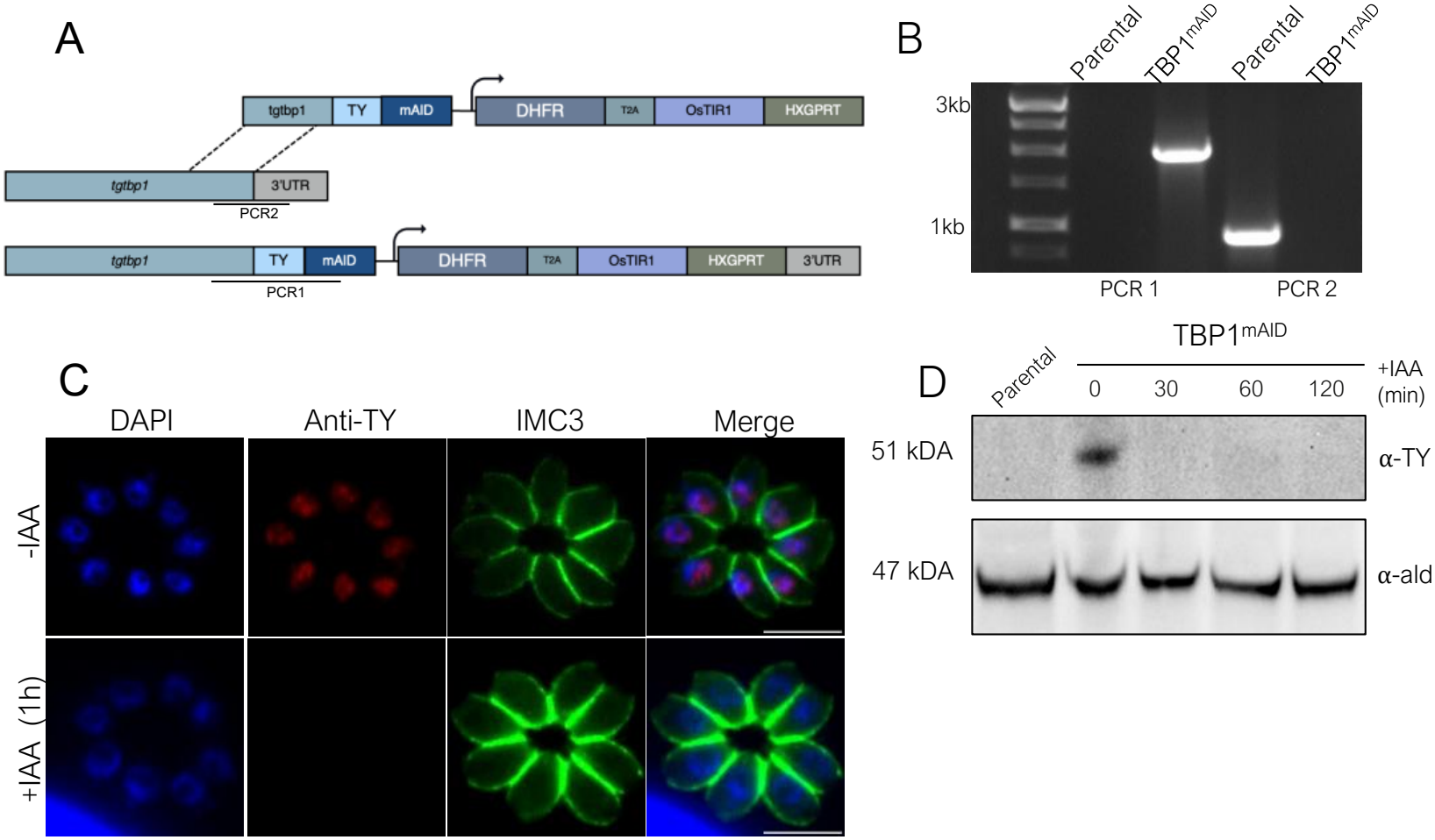
Inducible knockdown of TgTBP1. A. CRISPR-mediated strategy for disrupting the 3’UTR of *tgtbp1* with a mini-auxin inducible degron (dark blue), 5xTy tag (light blue) and OsTir1 (purple). The dhfr gene (grey) was inserted for selection of transgenic parasites with pyrimethamine. B. PCRs confirming genomic modification. PCR1 amplifies a 1910bp fragment only present in the transgenic line (TgTBP1^mAID-5xTy^) and PCR2 amplifies an 882bp fragment in the parental (RHΔKu80) genome. C. Western blotting of TgTBP1^mAID-5xTy^ lysates demonstrating rapid knockdown of TgTBP1^mAID-5xTy^ within 30 min of addition of IAA. Aldolase was included as a loading control. D. IFA of TgTBP1^mAID-5xTy^ parasites cultured 2 h –IAA (vehicle) and +IAA. Scale bars represent 5 µm.

### TgTBP1 depletion induces irreversible parasite death

To determine the phenotypic effect of TgTBP1^mAID-Ty^ depletion on tachyzoites, we performed plaque assays in the presence or absence of IAA. As expected, IAA or vehicle did not affect growth or plaque size of the parental strain (RHΔHXΔKu80). In contrast, TgTBP1^mAID-Ty^ tachyzoites did not form plaques in the presence of IAA over six days indicating that TgTBP1 is essential for parasite fitness (Fig. 3A). To further examine the effect of TgTBP1 ^mAID-Ty^ depletion, we assessed parasite replication rate by doubling assay. Significant defects were evident as early as 12 hours post-invasion in the presence of IAA, in which 89% of vacuoles failed to undergo a single round of division, while the remaining 11% of vacuoles had completed only one round of replication compared to the vehicle treated control in which 50% of vacuoles contained parasites that had undergone at least two rounds of endodyogeny (Fig. 3B). Given the severity of the replication defects, we sought to evaluate if even transient loss of TgTBP1 would have significant consequences for parasite survival and viability. To test this, we performed recovery assays, in which parasites were allowed to invade host cells, then subjected to knockdown conditions for 2-,4-,6-,and 12-hr, followed by wash-out of IAA and replacement with unsupplemented culture medium. Even brief TgTBP1 depletion resulted in a progressive decline in plaque number, with IAA treatment reducing plaque formation by 56% at 2 h, 74% at 4 h, 84% at 6 h, and 95% at 12 h (Fig. 3C). Collectively, these findings indicate that TgTBP1 is essential for tachyzoite viability, as even short-term loss of the protein has severe consequences for parasite survival.

**Figure 3.**
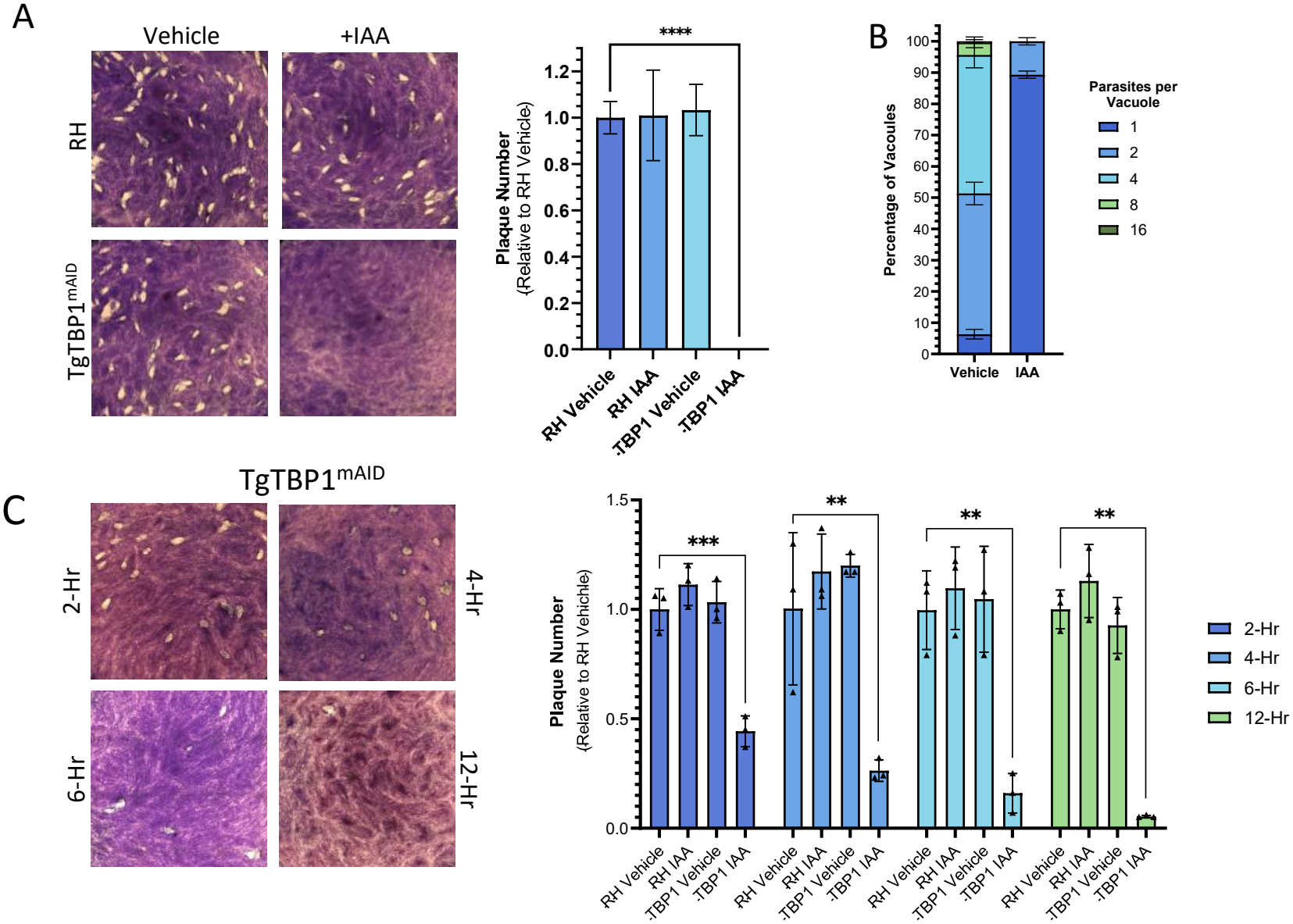
Loss of TgTBP1 causes significant defects in parasite vitality and replication. A. Plaque assays were conducted with the TgTBP1^mAID-5xTy^ and RHΔKu80 parasite lines –IAA (vehicle) and +IAA. Images are representative from three independent experiments after six days of growth. B. Doubling assays to evaluate parasite growth 12h after TgTBP1^mAID-5xTy^ knockdown, number of parasites per vacuole is plotted as a percentage of the total number of vacuoles. C. Recovery plaque assays were conducted on TgTBP1^mAID-5xTy^ and RHΔKu80 parasites following host cell inoculation. All experiments were done in triplicate, and unpaired t-tests performed for plaque and recovery assays, n = 3, **** = P-value < 0.0001. *** =P-value <0.001. ** =P-value <0.01.

### Loss of TgTBP1 rapidly leads to defects in daughter cell assembly

To further characterize the defect associated with TgTBP1^mAID-Ty^ knockdown, we performed immunofluorescence assays using a budding-associated marker, TgIMC3 (Fig 4A) to distinguish approximate cell cycle stages. In the absence of IAA, TgTBP1^mAID-Ty^ parasites divided by endodyogeny to result in the formation of two daughter parasites per replication cycle (31). At two hours post-TgTBP1^mAID-Ty^ knockdown, IMC3 staining in non-budding parasites appeared similar to control, suggesting that overall mother cell morphology is initially maintained. However, within budding mother cells, nascent daughters displayed aberrant morphological features, with 24% of budding vacuoles showing asynchronous division and uneven daughter development within the same parasitophorous vacuole. By four hours post TBP1 knockdown, asynchronous division increased to 66% of budding vacuoles and was accompanied by irregular bud morphology and positioning. By six and twelve hours post knockdown, asynchronous division was observed in 90% and 95% of vacuoles by six and twelve hours respectively, and interestingly, we also observed an irregular number of daughter buds per parasite. At six hours post knockdown, 16.3% of budding parasites contained more than two buds, and at twelve hours, the number of parasites with more than two buds increased to 20.6%. We also observed 11% of parasites at twelve hours with only a one-single bud (Fig 4C).

**Figure 4.**
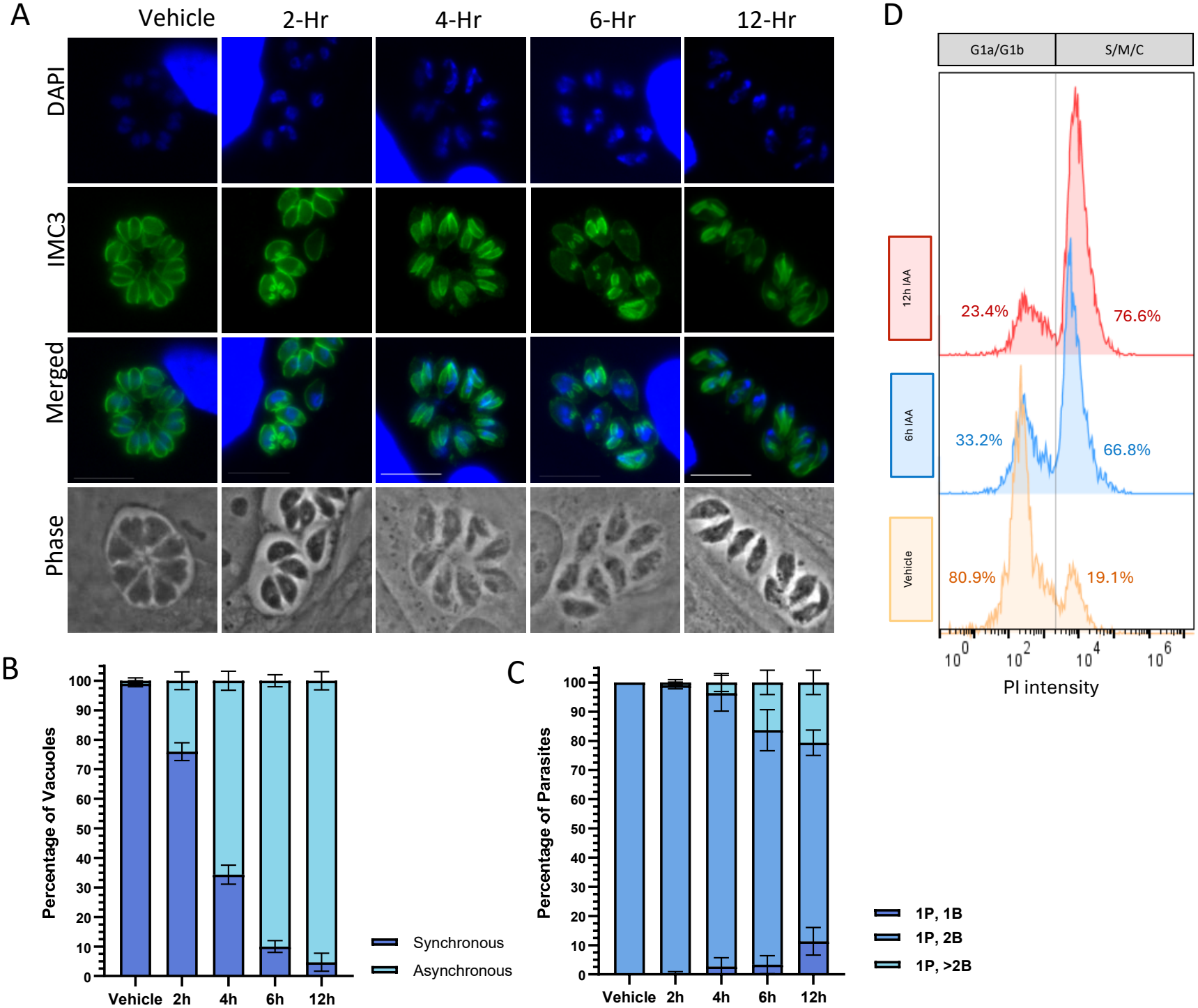
Loss of TgTBP1 results in severe replication defects. A. Immunofluorescence images of TgTBP1^mAID-5xTy^ cultured in –IAA (vehicle) and +IAA using DAPI and TgIMC3. Images are representative of budding defects and aberrant nuclear morphology from three independent experiments after 24h of growth and subsequent treatment. Scale bars = 10µm. B. Percentage of vacuoles with synchronous bud development. C. Percentage of budding parasites with typical bud counts (1P,2B) versus aberrant (1P, 1 or >2B) bud counts. Data from three biological replicates. D. Flow cytometry analysis of DNA content of TgTBP1 knockdown strains 6 and12h after auxin treatment. A representative result of three independent experiments is shown. The solid line shows the gate used to segregate G1 parasites (1N) and replicating (S, M, C: >1.8N) parasites. The indicated percentages represent the mean proportion of parasites with S, M, and C phase DNA content profiles across three biological replicates.

**Figure 5.**
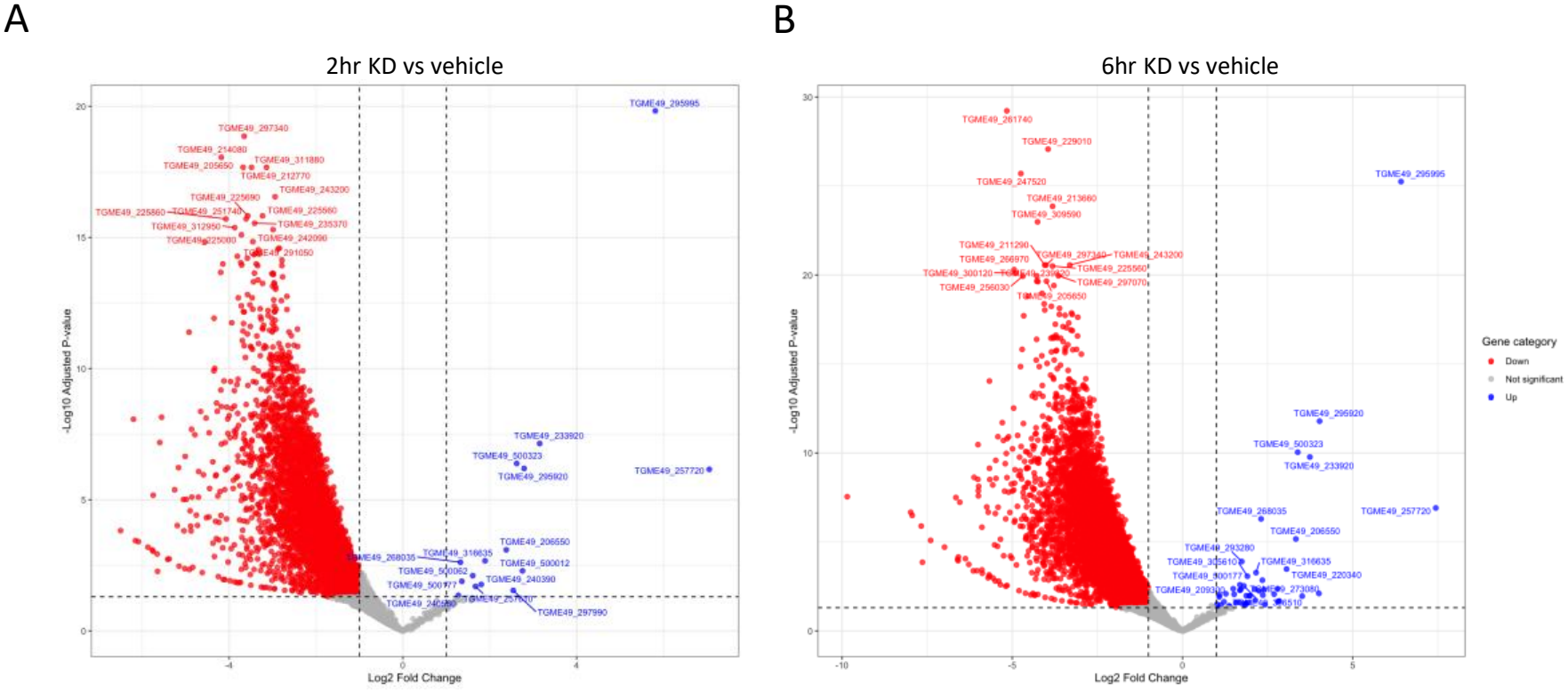
TgTBP1 downregulation causes global dysregulation of mRNA transcription. Volcano plots of differentially expressed genes in TgTBP1^mAID-TY^ knockdown parasites at 2h (A) and 6h (B) normalized to the apicoplast genome. Genes down- or upregulated twofold or more are in red and blue, respectively.

In addition to asynchronous division, at the four-, six-and 12-hour timepoints, we noticed many vacuoles that contained parasites with either enlarged nuclei or multiple nuclei that appeared to have successfully completed genome replication and mitosis but failed to initiate budding and cytokinesis. Flow cytometry analysis of nuclear DNA content corroborated our immunofluorescence findings, revealing a progressive shift in parasite DNA content following TgTBP1 knockdown. The proportion of parasites with a DNA content of >1.8N increased from 19.1% in the control to 66.8% and 76.6% at six and 12 hours post-knockdown, respectively (Fig. 4D). This accumulation of parasites with elevated DNA content is consistent with a population that has successfully replicated their genomes and completed mitosis, but in which cytokinesis has stalled, indicative of aberrant cell cycle progression. Collectively, these findings suggest that the fitness defects observed upon TgTBP1 depletion reflect a failure to properly coordinate the transition between mitosis and cytokinesis.

### Depletion of TgTBP1 leads to rapid downregulation of all protein-coding genes

To investigate the molecular basis for the abrupt parasite death observed upon TgTBP1 knockdown and to better understand the functional role of TgTBP1 in transcriptional regulation, we performed transcriptomic analysis during TgTBP1 depletion. Given the rapid onset of cellular defects and parasite death following TgTBP1^mAID-Ty^ knockdown, we collected RNA from cultures at two and six hours post-IAA treatment to capture early transcriptional changes prior to widespread cell death.

Initial differential expression analysis of TgTBP1^mAID-Ty^ using conventional DESeq2 normalization methods indicated significant downregulation of numerous nuclear-encoded transcripts, alongside an apparent upregulation of mitochondrial and apicoplast transcripts. This result was unexpected, as TgTBP1 is localized to the nucleus and is absent from both the apicoplast and mitochondrion, making it unlikely that organellar transcription would be directly and rapidly affected by perturbations in nuclear transcriptional activity. Given our hypothesis that TgTBP1 serves a core role in the initiation of transcription of all nuclear protein-coding genes, we postulated that a global reduction in nuclear transcript abundance could introduce a systematic bias into conventional RNA-seq normalization. Under this model, the apparent upregulation of apicoplast and mitochondrial transcripts would not reflect a true increase in organellar transcriptional activity, but rather their relative enrichment resulting from the widespread depletion of nuclear transcripts.

We therefore reanalyzed the RNA-seq data using apicoplast-encoded transcripts as an internal reference set. Because apicoplast transcription is not directly dependent on the nuclear-localized TgTBP1, apicoplast-encoded transcripts provided a reference population expected to remain comparatively stable during the short TgTBP1 depletion period. Apicoplast transcripts exhibited substantially less variation across treatment conditions than nuclear-encoded transcripts, supporting their use for normalization. Importantly, quantitative PCR measurements of loci within the nuclear and apicoplast genomes demonstrated that the ratio of apicoplast to nuclear genomic DNA remained stable throughout the 6-h knockdown period (Supplemental Fig. 2C), arguing against a change in genome copy number as an explanation for the observed transcriptomic shift.

Apicoplast-based normalization revealed a progressive reduction in nuclear-encoded mRNA abundance following TgTBP1 depletion, evident by 2 h and further pronounced at 6 h (Supplemental Fig. 2A and B). Consistent with this global shift, the distribution of log2 fold changes for nuclear-encoded genes was strongly skewed toward negative values at both time points (Supplemental Fig. 6D and E). The broad distribution of downregulated transcripts, together with the absence of strong functional enrichment for a restricted set of biological pathways, argues against a transcriptional response limited to specific gene-expression programs. Instead, these results support a model in which TgTBP1 depletion causes rapid and widespread impairment of nuclear mRNA transcription.

## Discussion

Precise regulation of gene expression is essential for *Toxoplasma* as it navigates diverse hosts, cell types, and environments throughout its life cycle. During the asexual stage, tightly coordinated waves of gene expression across the cell cycle allow the parasite to strike a critical balance between proliferation and persistence to maximize survival. While significant progress has been made in characterizing the DNA binding transcription factors and chromatin-level changes that create an environment permissive to transcription, the mechanisms by which the basal transcription machinery and RNA polymerases are subsequently recruited to target loci remain poorly understood.

In eukaryotic organisms, TBP serves as the initial factor in promoter recognition and plays a critical role in recruiting RNA polymerases to initiate transcription (6). In the present study, we identified three TBP homologues within *Toxoplasma* and demonstrated that one of these, TBP1 is absolutely essential for the transcription of protein-coding genes. To characterize the transcriptional consequences of TBP1 loss, we employed a transcriptomic approach to comprehensively quantify RNA species present in the parasite. While the purification and library preparation methods employed were not optimally suited for the reliable detection of smaller RNA molecules, such as microRNAs, we were nonetheless able to quantify several of the more abundant non-coding RNA classes, including splicing RNAs and tRNAs. Notably, the levels of these RNA species remained unchanged or slightly increased following a short period of TBP1 knockdown. We did, however, observe significant downregulation of 60 5.8S rRNA transcripts at both the 2h and 6h timepoints. While rDNA is transcribed as a single precursor by RNA Polymerase I and co-transcriptionally processed into the 18S, 5.8S, and 25S rRNA subspecies, we suspect the selective reduction of the 5.8S rRNA, with no significant changes in other rRNA, is unlikely to reflect global disruption of rDNA transcription (15, 16, 32). Rather, it may suggest altered 5.8S rRNA processing or stability, however, technical artifacts related to enrichment, library preparation, or read mapping cannot be excluded. Based on these findings, we conclude that TBP1 functions primarily in regulating the recruitment of RNA polymerase II to target promoters.

We observed a striking cellular phenotype following TgTBP1 knockdown, which manifested rapidly after protein depletion. Most notably, parasites exhibited defects in mitosis, cytokinesis, and daughter cell formation. Surprisingly, while daughter bud formation was quickly aborted, mitosis appeared to proceed to completion, resulting in the accumulation of parasites containing two genome copies and two distinct nuclei. This suggests that the signals driving the parallel processes of mitosis and cytokinesis in tachyzoites are distinct. Mitosis appears to be governed by a single initiating signal that drives the process to completion, whereas cytokinesis and daughter cell formation are regulated through multiple discrete steps, each requiring continued transcriptional input or the attainment of a specific threshold or signal before progression can occur.

Despite multiple attempts to immunoprecipitate epitope-tagged TBP1 from tachyzoites, TBP1 enrichment was achievable, yet we were consistently unable to reliably identify any associated proteins by mass spectrometry. This likely reflects a combination of factors, including the low abundance of TBP1, its inherent instability, and the transient nature of its interactions with other proteins. In well-characterized model organisms such as humans and yeast, TBP is known to function as a component of either the TFIID or SAGA complexes, both of which mediate RNA polymerase II recruitment to the promoter. We, and more recently others, have previously reported the absence of a conserved SAGA complex in *Toxoplasma*, where the primary GCN5 homologue essential for parasite viability, TgGCN5b, is associated with PHD chromatin reader domains and ApiAP2 DNA-binding transcription factors. Unlike its counterparts in other eukaryotes, TgGCN5b lacks any association with TBP or other TAFs (33, 34). We therefore propose that TBP1 most likely primarily associates with a TFIID-like complex. In humans, TFIID is composed of 13–15 subunits (TAF1–15), and the interaction between TBP with TAFs11/13 in the TFIID is indispensable for TBP recruitment (35, 36). BLAST searches of each of these components against the *Toxoplasma* genome identified ten proteins with varying degrees of sequence conservation relative to their human or yeast TFIID counterparts. The existence of an apicomplexan TFIID complex is further supported by proteomic data from *Plasmodium falciparum*, in which four of the six TAF homologues encoded in the *P. falciparum* genome, specifically TAF1, TAF2, TAF5, and TAF10 were identified as co-purifying proteins (37). Notably, however, TBP itself was not detected within this complex, further suggesting that the association between TBP and the broader basal transcription machinery may be relatively weak or transient in nature.

We also attempted to map the binding sites of TBP1 using CUT&Tag; however, this approach did not yield interpretable data. This outcome is not unprecedented, as similar methodologies applied to TBP homologues in other organisms have encountered comparable difficulties (38, 39). Although the TATA box motif is cited as the canonical binding site for TBP, the protein is known for its promiscuous DNA-binding behavior, interacting with both TATA-containing and TATA-less promoters (40–42). Even at promoters harboring a TATA motif, TBP frequently binds with low affinity and a high dissociation constant, posing significant challenges for conventional ChIP as well as the more recently developed CUT&RUN and CUT&Tag approaches (41, 42). Prior efforts to identify the genomic binding sites of TgTBP1 and TgTBP2 using ChIP-chip were likewise unsuccessful (unpublished dataset from Dr. M.A. Hakimi, ToxoDB). We therefore conclude that one or more of the following factors may underlie our inability to obtain meaningful CUT&Tag data: TBP1 is expressed at insufficient levels for reliable detection; the protein is inherently unstable; TBP1 exhibits low binding affinity for its target DNA; TBP1 occupancy is not consistent across the same gene in different cells; or TBP1 exhibits dynamic, positionally imprecise ("wobbling") association with promoter regions, precluding statistically robust peak calling. The sequence motif responsible for recruiting TBP1 to protein-coding gene promoters thus remains unknown.

Transcription start sites (TSSs) in *Toxoplasma* tachyzoites, bradyzoites, and sporozoites have been characterized, and several studies have sought to define the core sequence elements that constitute a *Toxoplasma* promoter (26, 27, 43). Collectively, however, these efforts have yielded limited mechanistic insight into how the parasite’s transcriptional machinery recognizes and engages TSSs. While deletion analyses have identified motifs associated with specific developmentally regulated genes, these elements are not broadly conserved across the genome (44). Furthermore, they share little to no sequence identity with canonical eukaryotic promoter elements, including the TATA box, the motif ten element (MTE), and the B recognition element (BRE), all of which are absent from *Toxoplasma* promoters (45). To date, the only sequence elements enriched genome-wide are the YGCATGCR motif, found at approximately 44% of TSSs, and the initiator (Inr) element, present at roughly 11% of protein-coding gene TSSs (26, 44, 46). The YGCATGCR motif is also prevalent across *Plasmodium* species genomes and most likely represents the binding site for AP2 family transcription factor AP2-EXP (47, 48). Consistent with this, TgAP2XI-3 has recently been implicated in binding this motif in *Toxoplasma* (49). While this association is unlikely to directly mediate PIC recruitment, the prevalence of the motif across TSSs suggests it may be recognized by additional AP2 proteins, in addition to AP2XI-3, reflecting the importance of that subset of genes in parasite survival.

Analyses of nucleotide composition and nucleosome occupancy in the vicinity of *Toxoplasma* TSSs suggest that transcription initiation occurs deep within the +1 nucleosome, implicating epigenetic "reader" domains, such as bromodomains and PHD fingers as key mediators of PIC recruitment (26). Together, these observations describe a transcriptional system that diverges substantially from the canonical eukaryotic model, and the sequence determinants of *Toxoplasma* promoter identity remain poorly defined. these findings underscore the need for systematic and innovative strategies to elucidate the mechanisms governing promoter recognition in this parasite. Understanding the mechanisms governing promoter recognition in this parasite will require systematic analysis of core components of the basal transcription machinery.

One of the most striking features shared among all three *Toxoplasma* TBP homologues is the presence of highly disordered loops embedded within their C-terminal DNA-binding domains. Intrinsically disordered N-terminal domains are a common characteristic of TBP homologues across eukaryotes, where they serve species-specific roles in regulating DNA binding and mediating protein-protein interactions (21, 50–52). While TgTBP1 possesses a comparatively shorter disordered N-terminal domain relative to TgTBP2 and TgTBP3, both TgTBP1 and TgTBP3 harbor larger disordered loops inserted within their DNA-binding domains. Despite the presence of these insertions, structural modeling predicts that the DNA-binding domain adopts a conserved overall fold. The conservation of these disordered loops among coccidians, together with the existence of a third coccidian-specific TBP homologue (TBP3) not found in other apicomplexan classes, points to a novel and lineage-specific regulatory mechanism governing TBP function in these parasites.

The failure of TgTBP2 and TgTBP3 to sustain transcription following TgTBP1 depletion indicates that TgTBP1 is the dominant TBP homologue supporting RNA polymerase II-mediated transcription initiation. Notably, non-coding transcripts were largely unaffected upon TgTBP1 depletion, raising the possibility that TgTBP2 and TgTBP3 fulfill distinct, non-redundant functions. The absence of key DNA-binding residues in TgTBP3 suggests that it is a poor DNA-binding protein, which likely explains its inability to compensate for the loss of TgTBP1, and implies that TgTBP3 instead carries out a regulatory role through protein-protein interactions. This could occur either through formation of heterodimers with TBP1 and/or TBP2 (a known regulatory mechanisms of TBP in humans and yeast, or through competitive binding of PIC components that directly interact with TBP such as TFIIA, TFIIB or TFIID thereby sequestering them from TBP1 or TBP2 (24, 53–55). TgTBP2, by contrast, is predicted to retain some DNA-binding capacity, yet it does not appear to regulate RNA polymerase II-driven protein-coding transcription. This raises the intriguing possibility that TgTBP2 is instead dedicated to supporting RNA polymerase I- and/or RNA polymerase III-mediated transcription of rRNA and tRNA, respectively. The comparatively rapid proliferation rate of *Toxoplasma* tachyzoites, completing the lytic cycle within just 6–8 hours, demands a highly robust translational machinery capable of sustaining the elevated rates of protein synthesis required for intracellular replication. In this context, the evolution of a TBP paralogue dedicated to maintaining the transcription of ribosomal and translational RNAs represents a logical adaptation.

## Conclusions

In summary, this study provides the first functional characterization of the basal transcription machinery in *Toxoplasma*, identifying TBP1 as an essential and non-redundant regulator of RNA polymerase II-mediated transcription of protein-coding genes. Our findings demonstrate that the three *Toxoplasma* TBP homologues have diverged substantially in both structure and function, with TBP1 serving as the primary driver of protein-coding gene transcription. The distinct structural features of TgTBP2 and TgTBP3, together with the apparent stability of non-coding transcripts upon TBP1 depletion, suggest that these homologues may serve specialized roles that are independent of RNA polymerase II transcription, though the precise nature of their functions warrants further investigation. More broadly, these findings highlight the extent to which the transcriptional machinery of *Toxoplasma* has diverged from the canonical eukaryotic model and underscore the importance of understanding how promoter recognition and transcription initiation are achieved in this parasite. Ultimately, a deeper mechanistic understanding of basal transcription in *Toxoplasma* may reveal novel vulnerabilities that could be exploited in the development of new therapeutic strategies against toxoplasmosis.

## Materials and Methods

### Cell Culture

Human foreskin fibroblasts (HFF) were grown in Dulbecco’s Modified Eagle Medium (DMEM) and supplemented with 10% fetal bovine serum (FBS) in a humified incubator at 37°C with 5% CO_2_. All parasite lines were maintained in media supplemented with 1% FBS. DNA and RHΔHXΔKu80 tachyzoites were resuspended in Lonza P3 Cell Solution [V4XP-3032], using a 4D-Nucleofector^®^ X Unit (AAF-1003X0) for electroporation. Transfected lines were cultured with pyrimethamine for selection and cloned by limiting dilution.

### Phylogenetic analysis and TBP homolog identification

TBP homologs were identified across a panel of 210 reference eukaryotic proteomes using three independent similarity search methods (BLASTP, DIAMOND, and MMseqs2), complemented by family-specific profile hidden Markov models built with HMMER. Domain boundaries were defined as the union of PF00352, SSF55945, and G3DSA:3.30.310.10 intervals to maximize sensitivity for divergent family members, and orthology was inferred using SonicParanoid with phylogeny treated as the primary evidence. Sequences were aligned using MAFFT under multiple strategies and filtered with Divvier, with alignment selection based on a minimum column occupancy threshold of 0.50; six trimming treatments were compared before a final alignment was selected. Phylogenetic trees were inferred using IQ-TREE under a site-heterogeneous profile mixture model (LG+C60+F+R4) with 1,000 ultrafast bootstrap and SH-aLRT replicates, and independently verified with RAxML-NG. Absences were escalated through four tiers: proteome BLASTP, profile hmmsearch, tBLASTn against coding sequences, and tBLASTn against the genome assembly, with genome-tier recovery reported as annotation failure rather than gene loss. Detection thresholds were calibrated against a reversed-sequence decoy set of 3,499,223 sequences, establishing a zero-false-positive threshold of 19.9 bits. Full methodological details are provided in the Supplemental Methods.

### Generation of TBP1 mAID tagging plasmid

Using the Site-Directed Mutagenesis kit (NEB E0554S), a BstB1 restriction site was inserted directly upstream of the S-linker into the mAID_5xTy_DHFR_OsTir1 plasmid (generously provided by Dr. Marc Jan Gubbels) with primers 1 and 2. The resulting plasmid was linearized by restriction digest with BstB1 and verified by whole plasmid sequencing.

### Generation of TgTBP1 Knockdown Lines

Inducible knockdown of the TgTBP1 protein was accomplished by integration of the mAID cassette containing a 5xTy tag, a mini-auxin inducible degron (mAID), and OsTir1 at the 3’UTR of the *tgtbp1* gene. An 823-bp region of gDNA upstream of the TgTBP1 stop codon was amplified with primers 3 and 4 from RHΔHXΔKu80 gDNA isolated using the Genomic DNA Extraction & Purification kit (NEB <u>#T3010)</u>. Complementary ends to the mAID_5xTy_DFHR_OsTir1_BstB1 plasmid were added using primers 5 and 6. The HiFi DNA Assembly kit (NEB #E5520S) was used to insert the TgTBP1 fragment and the resulting mAID_5xTy_DHFR_OsTir1_TgTBP1 plasmid was verified by sequencing. Primers 7 and 8 were used to amplify the TgTBP1 mAID repair cassette and 200ul PCR product was transfected into RHΔHXΔKu80 parasites. Primers 9 and 10 were used to amplify the endogenous 3’utr of *tgtbp1*.

For CUT&TAG analysis, a 3xHA epitope tag and *dhfr* drug-selection cassette was incorporated at the 3’UTR of the *tgtbp1* locus. The 4kb pLIC 3xHA-dhfr repair cassette was amplified using primers 11 and 12 and 150ul PCR product was transfected into RHΔHXΔKu80 parasites. Primers 9 and 10 were used to amplify the endogenous 3’utr of *tgtbp1* and primers 13 and 14 were used to check the tgtbp1-HA-DHFR junction.

### Western blotting

Protein was isolated from intracellular parasites by harvesting resuspending harvested parasites in RIPA lysis buffer supplemented with a protease inhibitor cocktail (Research Products International Corp P506001). Samples were then sonicated using a QSonica Q800R3 at 85% amplitude for 2 min 30s. Insoluble material was pelleted and removed. The concentrations of lysates were determined using a BCA protein assay kit (Thermo Fisher Scientific 23227), and 25-100 ug of protein was used for Western blotting. Protein samples were separated by SDS-PAGE in 4%–15% Bis-Tris gels with MES buffer and transferred using Trans-Blot^®^ Turbo™ Midi PVDF Transfer Packs (#1704157EDU). Membranes were blocked in 4% non-fat milk and incubated in primary and secondary antibodies diluted in 4% non-fat milk. The following antibodies were used: anti-Ty (generously provided by Diego Heut) diluted 1:1000, Anti-Plasmodium aldolase-HRP (ab38905) diluted 1:2,000, and anti-mouse HRP (GE NA931) diluted 1:5000. Pierce Enhanced Chemiluminescence (ECL) detection reagent (Thermo Fisher Scientific 32109), and BioRadV3 Chemidoc Imager was used to visualize blots.

### Immunofluorescence assays

Parasites were inoculated into 24-well plates of confluent HFFs containing coverslips and cultured (±IAA/vehicle, 95% ethanol). Coverslips were then fixed with 4% paraformaldehyde and then permeabilized in 2% Triton X-100 in 3% bovine serum albumin (BSA). Samples were blocked in 3% BSA, and all antibodies used were diluted in 3% BSA. Primary antibodies include anti-IMC3 (generously provided by MJ Gubbels) and anti-Ty were diluted 1:2000 and 1:1000, respectively. Secondary antibodies include anti-rabbit Alexa Fluor 594 (Thermo Fisher Scientific A11012), and anti-mouse Alexa Fluor 488 (Thermo Fisher Scientific A11001) were diluted 1:5000. After antibody incubations, samples were incubated with DAPI (Invitrogen D1306) in 3% BSA. The coverslips were mounted to slides with Vectashield mounting media (Vector Laboratories H1000), then visualized and imaged with a Nikon Eclipse Ni-E upright fluorescence microscope and NIS-Elements software.

### Growth Assays

Plaque and recovery assays were performed to assess the effect of TgTBP1 knockdown on *Toxoplasma* growth. For both, 200 syringe lysed tachyzoites were inoculated into 12-well plaques of confluent HFFs in standard growth media. For plaque assays, media was supplemented with IAA or vehicle and left to grow at 37°C for 6 days. For recovery assays, tachyzoites were allowed 2 hours for invasion. Media containing extracellular parasites was then removed and replaced with standard growth media IAA or vehicle. Following treatment, media was removed, washed out and grown for 6 days at 37°C in standard growth media. Cells were then fixed in methanol, stained with crystal violet, and imaged with an EVOS M700 microscope. Plaque number was quantified using the ImageJ software. An unpaired t-test from three independent replicates for each experiment calculated using GraphPad Prism.

Doubling, or replication assays, were used to determine *Toxoplasma* replication rate during TgTBP1 depletion. Intracellular TgTBP1^mAID^ and RH parasites were harvested, then equal amounts of tachyzoites were allowed 2 hours for invasion. Following invasion, media and extracellular parasites were removed and replaced with standard growth media containing IAA or vehicle. Cells were fixed with methanol and stained with Hema3 Staining Solutions I and II. The number of parasites per vacuole was counted for 100 vacuoles. Three independent experiments were conducted.

### Flow Cytometry

Parasite DNA content was evaluated by flow cytometry using propidium iodine staining of tachyzoite DNA. HFF monolayers were infected and left overnight to grow at 37°C. The next day, TgTBP1^mAID-Ty^ parasites were treated with auxin for 6 h, 12 h, or vehicle for 12 h. Parasites were harvested by scraping into PBS, lysed through an 18G needle, then filtered with a 3-um filter. Parasites were pelleted by centrifugation at 1500 rpm for 10 min. Media was aspirated, and parasites were resuspended in 150 uL cold PBS and 350 uL ice-cold 100% molecular grade ethanol. Samples were then stored at -20°C in 70% ethanol until day of FACS scan analysis. The day of analysis, samples were pelleted at 3000 rpm for 10 min, and the pellet was resuspended in DPBS with 2% FBS and 0.05% sodium azide. Data was collected on a BD Accuri C6 plus flow cytometer and analyzed using FlowJo software v10.7.1 (Ashland, OR, USA). A representative plot was shown, and the percentage of elevated DNA-content per condition was calculated from three independent experiments.

### RNA Sequencing and Analysis

TgTBP1^mAID-Ty^ parasites were cultured for 36 hours and treated with ± IAA for 2 or 6 hours. Intracellular parasites were harvested from two T-182s for each sample, syringe lysed, filtered through a 3-um filter and pelleted. To harvest RNA, parasite pellets were resuspended in TRIzol^TM^ (Invitrogen, 15-596-026), vortexed, then incubated 5 min at room temperature. Phenol chloroform was added, incubated at room temperature, then pelleted by centrifugation at 4°C at 15,000rpm for 15min. Isopropanol was added to the aqueous phase, incubated at 10 min at room temperature and pelleted by centrifugation at 4°C at 15,000rpm for 10min. The pellet was resuspended in 70% ethanol, pelleted by centrifugation at 4°C at 7500 rpm for 5 min and residual ethanol was removed. The RNA pellet was then resuspended in DEPC treated water (Invitrogen, 4387937), followed by DNase treatment using the TURBO DNA-*free*™ Kit (Thermo Fisher Scientific AM1907) per the manufacturers’ instructions.

RNASeq library preparation and sequencing were performed at the Hubbard Center for Genome Studies at the University of New Hampshire. Libraries were prepared using the KAPA HyperPlus RNA Library Preparation Kit with poly(A) selection according to the manufacturer’s protocol. Libraries were sequenced on an Illumina NovaSeq 6000 platform to generate 250-bp paired-end reads. Sequencing reads were trimmed using cutadapt v2.6 to remove adapter sequences and low-quality bases. Trimmed reads were initially aligned against a combined human and *Toxoplasma gondii* reference genome using HISAT2 v2.2.1. Reads aligning to *T. gondii* were extracted and subsequently remapped to the T. gondii ME49 reference genome (ToxoDB-68_TgondiiME49). To enable normalization using organellar transcripts, the nuclear reference genome and annotation were supplemented with the apicoplast genome sequence U87145.2 obtained from the NCBI, and a corresponding combined genome annotation was generated. Gene-level read counts were generated using featureCounts v2.1.1 with exon features from the corresponding GFF annotation. For differential expression analysis, exon-level counts were aggregated by the gene identifier.

Differential expression analysis was performed using DESeq2 1.52.0. Because TgTBP1 depletion was expected to produce a substantial global reduction in nuclear-encoded transcript abundance, conventional size-factor estimation based on the assumption that most genes remain unchanged was considered potentially inappropriate for this dataset. Size factors were therefore estimated using the DESeq2 estimateSizeFactors function with apicoplast-encoded genes specified as control genes. The stability of apicoplast transcripts was evaluated by examining their expression across treatment conditions. Genes with fewer than 10 total counts across all samples were excluded prior to differential expression analysis. Variance-stabilizing transformation (VST) was used for exploratory visualization and principal component analysis. Differential expression was assessed for TgTBP1mAID-Ty parasites relative to untreated controls at 2 and 6 h following IAA treatment, as well as for the 6-h versus 2-h knockdown comparison. Log2 fold changes were shrunk using the apeglm method to improve estimation of effect sizes for genes with low counts or high variance.

### Quantitative Real-Time PCR (qRT-PCR)

Genomic DNA was isolated using the DNeasy® Blood and Tissue kit (Qiagen, 69506). Real-time PCR reactions were prepared using the GoTaq® qPCR Master mix (Promega, A6001). To measure copy number, primers 13&14 were used to amplify 146-bp of the nuclear-encoded B1 gene (TGME49_304870), and primers 15&16 were used to amplify 136-bp of elongation factor tu, apicoplast, putative gene (TGME49_302050). Reactions were set up and cycled according to the manufactures protocol for MicroAmp 0.1mL Fast Optical 96-well plates. For cycling, the plate was heated for 95°C for 2 minutes, then cycled 40 times [95°C for 5 seconds, 61C, 30 seconds]. A melt curve [95°C for 15 seconds, 61C for 1 minute, and 95°C for fifteen seconds]. The Applied Biosystems 7500 Fast Real-Time PCR system was used to perform and analyze qRT-PCR results. Three independent experiments were run and graphed using GraphPad Prism.

## Data availability

All relevant data are within the manuscript and its Supplementary Information files. The raw DNA and RNA reads used have been submitted to NCBI GEO under the accession number GSE360934.

## Acknowledgements

The authors gratefully acknowledge the contributions of Malorie Nitz and Robert Kelly during the early stages of this project. Research reported in this publication was supported by the NH-INBRE program and the Center for Integrated Biomedical and Bioengineering Research (CIBBR) through grants from the National Institute of General Medical Sciences of the National Institutes of Health under Award Numbers P20GM103506 and P20GM113131, respectively. Additional support was provided by the New Hampshire Agricultural Experiment Station through Hatch Award NH00729 (VJ) and a Graduate Student Research Assistantship to OHB. The funders had no role in study design, data collection and analysis, decision to publish, or preparation of the manuscript.

---

Supplemental Figure 1: Divergence of TBP homologs in *Toxoplasma gondii*. A. Structural prediction of TgTBP1 (red), TgTBP2 (purple) and TgTBP3 (teal) with *H. sapiens* TBP (cream) showing phenylalanine residues important for DNA binding. B. Alignment of the DNA binding domains of TBPs in *Toxoplasma, P. falciparum, and H. sapiens*. Lysine (green), arginine (blue), and phenylalanine (purple) residues important for TBP-DNA interaction are highlighted.

Supplemental Figure 2. Transcription of nuclear and apicoplast encoded genes during TBP1 knockdown. A. Boxplot summarizing the median VST expression of nuclear genes per sample grouped by condition. B. Boxplot of apicoplast genes only displaying the distribution of VST values for apicoplast genes across samples. Apicoplast expression remains relatively similar across conditions. C. Real-time PCR to determine the relative levels of an apicoplast gene, elongation factor tu, apicoplast, putative (<u>TGME49_302050</u>) to nuclear locus (B1 gene) during TgTBP1 knockdown, n = 3. D-E. Histogram displaying Log fold change following TgTBP1 KD. F. Representative immunofluorescence images of TgTBP1^mAID-5xTy^ cultured in –IAA (vehicle) and +IAA using DAPI, TgIMC3, and streptavidin.****P-value < 0.0001. *** P-value <0.001. **P-value <0.01

Supplemental Table 1. Genomic and structural features of apicomplexan TBPs identified on VEuPathDB.

Supplemental Table 2. Accession data for proteomes analyzed to identity TBP homologues.

Supplemental Table 3. Accession data for genomes analyzed to identity TBP homologues.

Supplemental Table 4. RNAseq analysis during TgTBP1 inducible knockdown, normalized to apicoplast encoded transcripts.

Supplemental Table 5. Primers used in this study.

